# Identification of one local RNA secondary structure in SARS-CoV-2 genome that mediates viral polymerase recombination

**DOI:** 10.64898/2026.11.30.770391

**Authors:** Xingjian Wang, Thandowethu Shabangu, Jiayu Xu, Marta Soszynska-Jozwiak, Elzbieta Kierzek, Ryszard Kierzek, Sizhen Li, Liang Huang, Mingyi Zhu, Susan R. Weiss, David H. Mathews, Yan Sun

## Abstract

Viral recombination plays an important role in virus evolution. However, the molecular mechanisms underlying viral recombination, particularly non-homologous recombination, remain poorly understood. Defective viral genomes (DVGs), generated through non-homologous recombination, are important viral RNAs that can influence viral pathogenesis. Here, we used SARS-CoV-2 DVGs to investigate the mechanisms of non-homologous recombination. We previously identified a strong association between DVG recombination sites and local RNA secondary structures in the SARS-CoV-2 genome. To further study their functional roles, we first identified DVG-associated RNA structures within the SARS-CoV-2 genome and then developed a mini-replicon system to evaluate five pairs of concatenated structures for their ability to promote viral polymerase (Vp) recombination. Among these, pair 3 (P3) significantly promoted Vp recombination. To validate this finding during infection, we rescued two mutant viruses with or without the P3 structure. Notably, the presence of P3 significantly increased recombination events within the genomic region spanned by this structure, supporting its role in promoting Vp recombination during infection. Further mutagenesis identified 12-nt helices within P3 that was sufficient to promote Vp recombination in the mini-replicon system. DMS, CMCT, and SHAPE probing further supported P3 structure formation in the mini-replicon constructs. Together, our findings establish an approach to systematically identify and functionally validate RNA structures that promote non-homologous recombination, providing a framework for investigating recombination mechanisms in SARS-CoV-2 and other coronaviruses.

## Introduction

SARS-CoV-2 caused the recent pandemic, resulting in significant economic and public health losses. While effective vaccines reduced the burden of acute illnesses and mortality, according to the recent WHO data (www.who.int/publications/m/item/covid-19-global-risk-assessment--version-10), SARS-CoV-2 continues to circulate in human population, and the emergence of new variants remains an ongoing concern. SARS-CoV-2 belongs to the *Betacoronavirus* genus and contains a positive-sense ∼30 kb RNA genome(Llanes et al. 2020). Roughly two-thirds of the genome encodes 16 nonstructural proteins that mediate intracellular membrane remodeling and form the viral polymerase complex responsible for viral replication and transcription. The remaining one-third encodes structural and accessory proteins. Among these, the spike (S), membrane (M), E, and nucleocapsid (N) proteins are essential for virus particle assembly(Perlman and Netland 2009).

One important evolutionary mechanism in coronaviruses is viral recombination, in which the viral polymerase switches between RNA templates at the same or different genomic locations(Wells et al. 2023). When this switching occurs intermolecularly, it can combine two distinct genomes, potentially allowing the virus to acquire new advantageous evolutionary traits. When it occurs intramolecularly, it can generate genomic variations such as deletions and insertions. A large-scale recombination study applied the RIPPLES pipeline to millions of SARS-CoV-2 genomes and revealed a strongly non-uniform distribution of recombination sites, with a significant enrichment toward the 3′ portion of the genome past the 5′ of the S gene(Turakhia et al. 2022; Li et al. 2024). In addition to S, other genomic regions including pp1b upstream of S, orf8, and N have also been reported as recombination hotspots using different bioinformatic approaches(Yang et al. 2021). However, results from these studies are highly variable depending on the computational methods used, availability of parental lineages, lineage-defining mutations, and other factors. Experimental validation of these recombination hotspots remains challenging. Further, the molecular mechanisms governing viral recombination remain largely unknown.

Deletion-type defective viral genomes (DVGs) are ubiquitously generated during coronavirus replication, including SARS-CoV-2(Makino et al. 1985; Hofmann et al. 1990; Mendez et al. 1996; Penzes et al. 1996; Raman and Brian 2005; Gribble et al. 2021; Zhou et al. 2023). They arise when the viral polymerase recombines at two distinct genomic locations—a process known as non-homologous recombination—resulting in internal deletions between a break point (viral polymerase drops off the template) and rejoin point (viral polymerase reinitiates at the template), thereby removing genes essential for the viral life cycle. As DVGs’ break and rejoin points are far away from canonical transcriptional-regulatory signal (TRS)-mediated polymerase jumping, they are distinct from coronavirus subgenomic RNAs (sgRNAs) that serve as viral mRNAs to make viral proteins. Studies in other viruses generating deletion DVGs, such as influenza, have shown that DVGs are critical modulators of viral pathogenesis mainly via direct interference and robust interferon (IFN) stimulation(Nayak et al. 1985; Kupke et al. 2019). For SARS-CoV-2, both our work and that of others have identified DVGs in *in vitro* infections and in clinical specimens from COVID-19 patients(Desai et al. 2020; Ogando et al. 2020; Daamen et al. 2021; Jaworski et al. 2021; Wyler et al. 2021; Zhou et al. 2023). DVG abundance positively correlates with type I and type III IFN responses, suggesting that SARS-CoV-2 DVGs also possess immunostimulatory activity. Interestingly, asymptomatic COVID-19 patients exhibit lower levels of DVGs compared to symptomatic individuals, indicating a potential role for DVGs in symptom development(Zhou et al. 2023). Given that SARS-CoV-2 DVGs arise through viral recombination and play a significant role in viral pathogenesis, this project aims to use DVGs as the model to investigate the molecular mechanism by which SARS-CoV-2 viral polymerases recombine.

Previously, our bioinformatic analyses indicated that DVG recombination sites are not random. Using the Virus Recombination Mapper (ViReMa) algorithm(Routh and Johnson 2014), we found that DVG break points cluster at the 3′ end of the viral genome, while rejoin points are predominantly localized to two genomic regions. Together, these define two conserved genomic hotspots for SARS-CoV-2 recombination positions, A and B. Hotspot A is defined by a rejoin point ranging from ∼700 to 2500 and a break point from 28,200 to 29,750. This hotspot contains a large deletion ablating nearly the entire viral genome, leaving the 5′ and 3′ untranslated regions (UTRs) and a small, truncated, fragment of nsp1. In contrast, hotspot B is defined by a rejoin point position between ∼27,000 and 29,400 and a break point within the same range as hotspot A. This hotspot eliminates genomic region encoding orf7a/7b, orf8, and N and is conserved both *in vitro* and in patients(Zhou et al. 2023). More importantly, SARS-CoV-2 genomic secondary structures have been mapped in infected cells using Crosslinking of Matched RNA and Deep Sequencing (COMRADES)(Ziv et al. 2020; Zhou et al. 2023). Our published data revealed a strong correlation between DVG recombination sites and these genomic secondary structures. Furthermore, we found that such structures significantly reduced the nucleotide distance between viral recombination sites(Zhou et al. 2023). Based on these observations, we hypothesize that RNA secondary structures facilitate viral polymerase template switching, thereby promoting recombination events that generate DVGs.

To test the hypothesis, in this study, we first identified all COMRADES-identified genomic structures located near DVG recombination sites as DVG-associated structures. We found that approximately 70% of these structures were located within hotspot B, with the majority representing local rather than long-range interactions. To assess their impact on viral polymerase recombination and DVG generation, we developed a mini-replicon system consisting of three helper plasmids expressing the functional viral polymerase (Vp)(Luo et al. 2021) and one mini-replicon backbone construct. Using this system, we evaluated five pairs of associated structural sequences in hotspot B for their ability to mediate Vp jumping. Among them, pair 3 (P3) promoted Vp recombination. To further validate P3 function in an infection context, we designed a modified SARS-CoV-2 genome in which the ORF7a–N region was replaced with a mini-replicon construct either containing (P3 virus) or lacking (BKB virus) the P3 structure. We rescued and serial passaged the BKB and P3 viruses and sequenced the resulting viral stocks for their DVG composition. Our data showed that P3 virus significantly increased the recombination events within the genomic region P3 structure spans as compared to BKB virus, supporting P3’s role in promoting the Vp recombination during infection. Structure mapping by DMS, CMCT, and SHAPE supported the formation of P3 in the mini-replicon system(Sloma and Mathews 2015). Further mutagenesis studies revealed that a 12nt helical structure within P3 is sufficient to drive Vp recombination in the mini-replicon system. Together, our results strongly support an important role for local RNA secondary structures in mediating non-homologous recombination within SARS-CoV-2 hotspot B. In addition, our study establishes an approach to systematically identify and functionally validate RNA structures that facilitate Vp recombination during viral infection. These methods can be extended to different SARS-CoV-2 variants and other coronaviruses, providing valuable tools to study the mechanisms of viral recombination and identify recombination-prone structures.

## Results

### Identification of potential genomic RNA structure candidates associated with DVG recombination sites

Previously, we identified a strong correlation between DVG recombination sites (E′ and V′ in Fig. 1A) detected by ViReMa and genomic structures defined by COMRADES(Ziv et al. 2020). We then compiled all genomic helices with DVG recombination sites located within or near them (±5 nts) and ranked these structures based on the abundance of their corresponding DVGs (Table S1). We found that most of the correlated helices are local rather than long-range, and approximately 70% of these RNA structures were within one previously identified DVG hotspot, hotspot B. We then focused on the top 30 sequences in these helices and found that there were overlapping sequence regions among them. Sequences with overlapping regions were thus concatenated to generate longer segments encompassing multiple correlated structures. Using this approach, we defined five pairs of viral structural sequences, named P1, P2, P2′, P3, and P4, that collectively include most of top 30 structures from the correlation analysis. These pairs have associated rejoin regions, named R1, R2, R3, and R4, with genomic positions and sequences are listed in Table 1A. The genomic positions and sequences of corresponding break regions, named B1, B2, B3 and B4 are provided in Table 1B. P2 and P2′ share the same rejoin region, R2, however they have different break regions (B2 and B3). P2 and P3 share the same break region, B2, but have different rejoin regions (R2 and R3).

**Figure 1.**
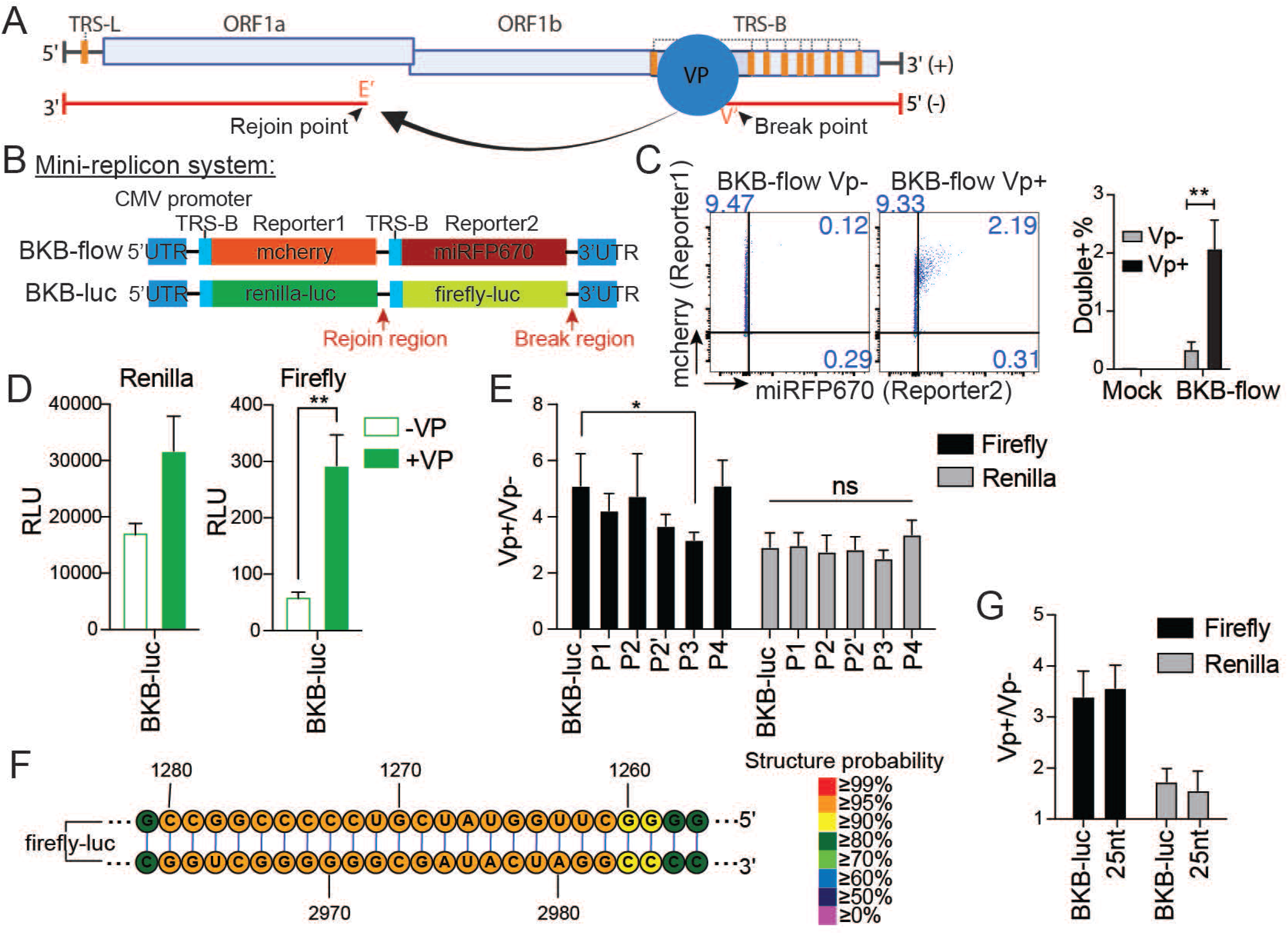
Identification of one candidate structural pair (P3) that exhibited the ability to mediate viral polymerase jumping in mini-genome system. **(A)** Schematic representation of DVG generation from a positive-sense viral genomic RNA template. The V′ site indicates the break point at which the Vp dissociates from the template, whereas the E′ site indicates the rejoin point at which the polymerase reassociates with the template. **(B)** Schematic of two mini-replicon backbone (BKB) constructs in the pcDNA3 vector, each containing a 5′ UTR, two reporter sets (both under the N gene body TRS), and a 3′ UTR. One reporter set (BKB-flow, mCherry and miRFP670) was used for flow cytometry, while the other (BKB-luc, Renilla and firefly luciferase) was used for dual-luciferase assays (DLR). Red arrows indicated the insertion sites of candidate secondary structures. **(C)** BKB-flow was transfected with (Vp+) or without (Vp-) 3 helper plasmids producing functional Vp. Representative flow plots were shown, and quantification of double positive cells were shown on the right. N=3, mean ±SEM, ** p < 0.01 by paired t-test. **(D)** BKB-luc was transfected with (Vp+) or without (Vp-) 3 helper plasmids, followed by dual luciferase assay. The expression of renilla-luc and firefly-luc for Vp- and Vp+ was graphed. N=3-5, mean ±SEM, ** p < 0.01 by paired t-test. **(E-G)** Five pairs of genomic structural sequences **(E)** and one pair of artificial complementary sequences **(G)** were inserted in BKB-luc and then transfected with (Vp+) or without (Vp-) helper plasmids. Vp+/Vp- ratios of all constructs were shown for two reporters. N=5, mean ±SEM, *P <0.01 by one-way ANOVA. The base-paring prediction of 25nt was shown in **F**.

**Table 1A.**
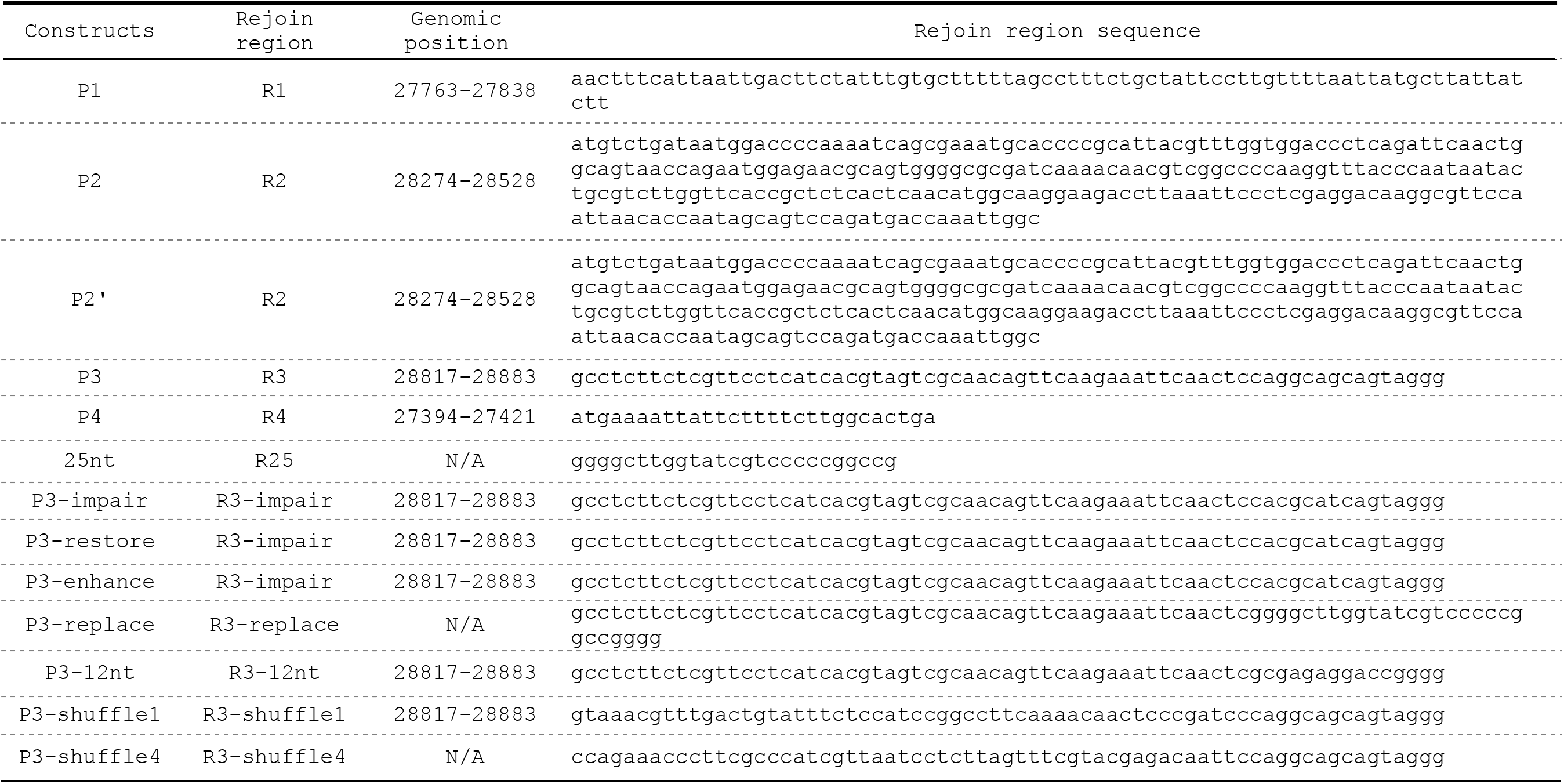
Viral rejoin region sequences from structural pairs. P1, P2, P2’, P3, and P4 are structures with rejoin regions R1, R2, R2, R3, and R4, respectively. The remaining structures below were designed to test P3 and the determinants that lead to DVG formation.

**Table 1B.**
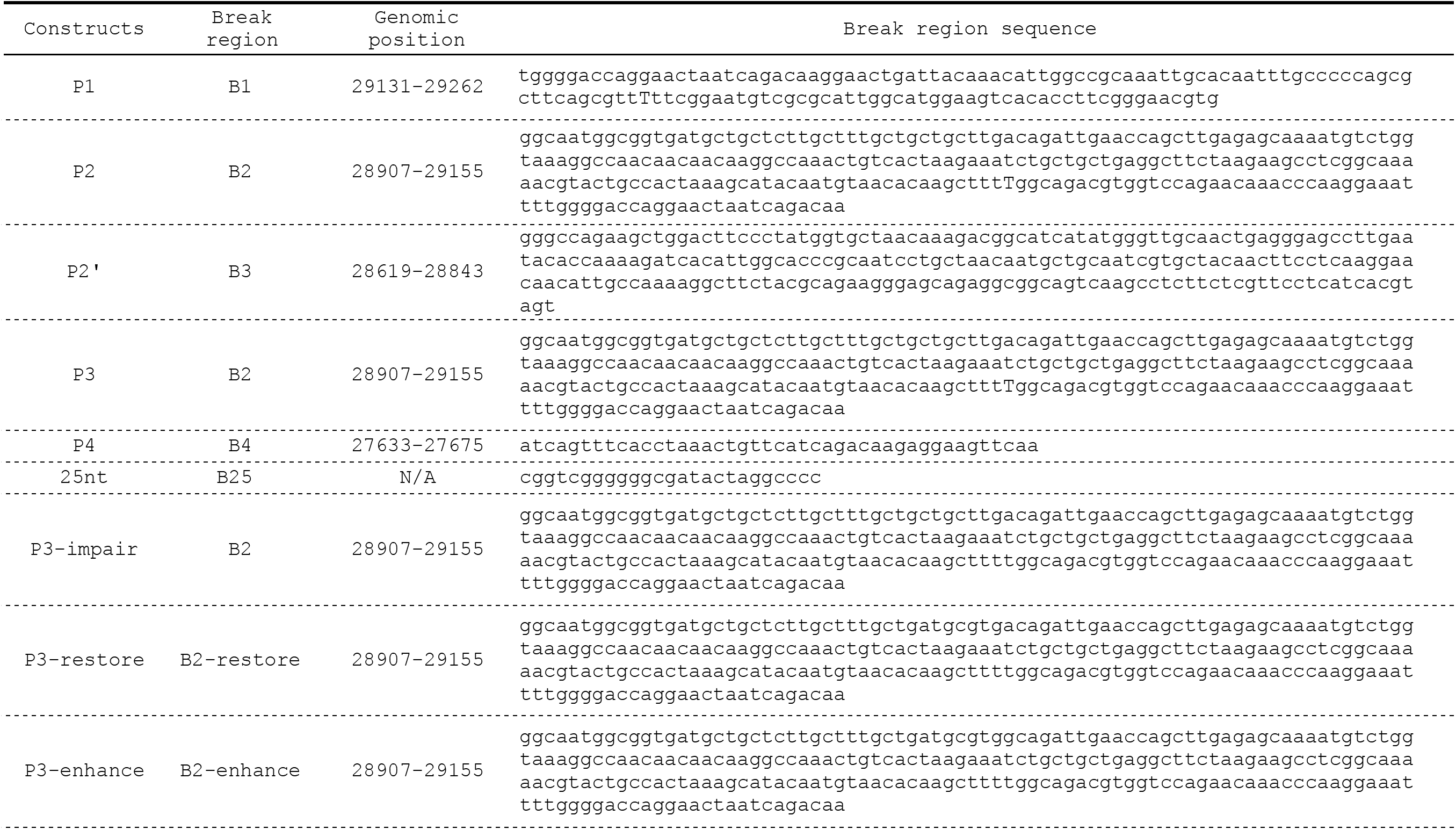
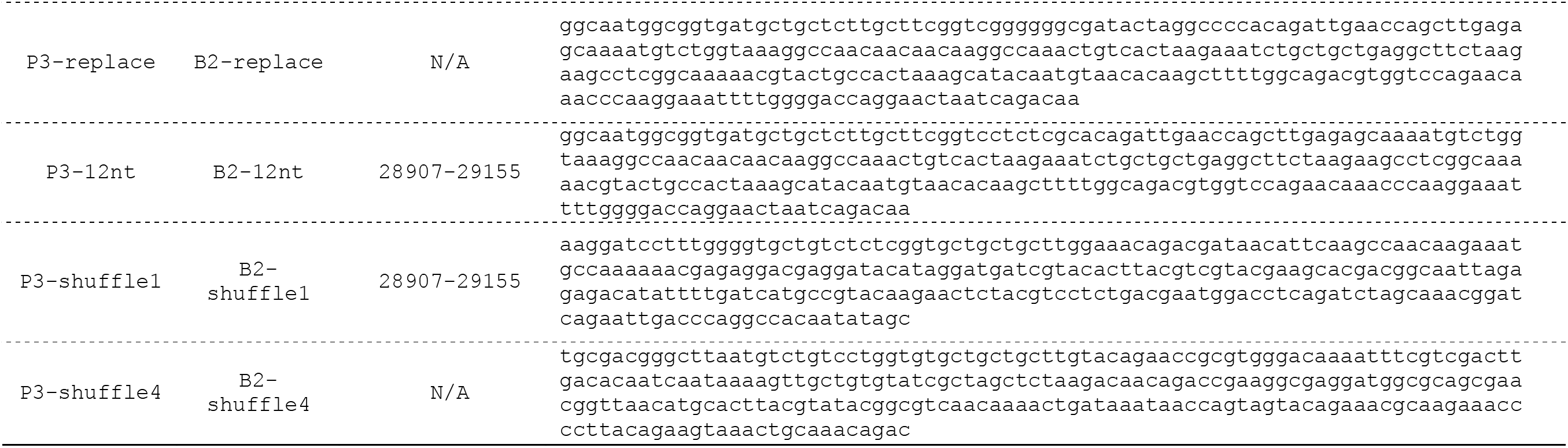
Viral breakpoint region sequences from structural pairs. P1, P2, P2’, P3, and P4 are structures with break regions B1, B2, B3, B2, and B4, respectively. The remaining structures below were designed to test P3 and the determinants that lead to DVG formation.

### P3 showed activity to facilitate viral polymerase recombination in mini-replicon system

To test whether the five pairs of viral helices mediate Vp recombination, a mini-replicon system was developed. This system contains three helper plasmids expressing all non-structural proteins (nsps) of SARS-CoV-2(Luo et al. 2021) and one mini-replicon backbone construct. The backbone construct contains the 5′-untranslated region (UTR) and 3′-UTR that are necessary for viral replication/transcription and two reporter genes in between two UTRs, both of which are under body transcriptional regulatory sequences (TRS-B) of viral N protein (Fig. 1B). We first used mcherry (reporter 1) and miRFP670 (reporter 2) and applied flow cytometry of transfected cells to measure their expression levels in the absence (Vp-) and presence (Vp+) of helper plasmids. We observed that the majority of reporter 2 expressions were dependent on Vp. As expected, all cells expressing miRFP670 were also positive for mcherry, mimicking the transcription of viral structural proteins (Fig. 1C). In contrast, about 9-10% of total cell population only expressed mcherry (reporter 1) regardless of Vp presence, indicating that the expression of reporter 1 was not mainly driven by viral polymerase (Fig. 1C). Flow cytometry measures fluorescence at the single-cell level but can be limited by cellular autofluorescence and detection thresholds of the machine.

To improve assay sensitivity and facilitate screening, we switched to a dual-luciferase reporter (DLR) assay using Renilla luciferase (renilla-luc, reporter 1) and firefly luciferase (firefly-luc, reporter 2) to screen genomic structures. Luciferase reporters generate light through enzymatic reactions without external excitation, resulting in low background and a high signal-to-noise ratio(Auld and Inglese 2004). Consistently, Vp expression resulted in only an approximately 2-fold increase in renilla-luc activity compared to Vp- condition, but produced a greater, about 5-fold increase in firefly-luc activity (Fig. 1D). These results confirmed that reporter 2 (firefly-luc) was primary produced by Vp-mediated transcription, whereas reporter 1 (renilla-luc) was much less dependent on Vp activity.

Therefore, we inserted the 5 pairs of structure candidates flanking the two ends of firefly-luc, with the rejoin region at the 5′ end and the break region at the 3′ end (red arrows in Fig. 1B). The positive structure is expected to guide Vp to recombine, which would omit the firefly-luc gene and thus reduce its expression relative to renilla-luc. We found that upon insertion, P3 led to a significant reduction specifically in firefly-luc expression, while no statistical differences were observed among all constructs for renilla-luc, indicating a relatively similar transfection efficiency (Fig. 1E). P1 and P2′ showed a trend towards reduction, but this was not a significant change for these two constructs. To examine whether any inserted secondary structure would specifically decrease firefly-luc expression, one pair of non-viral structure containing 25 nucleotides (nts) of completely complementary sequences (25nt, sequences in Table 1) was designed. The predicted 25nt RNA structure in BKB-luc background had a estimated base pairing probability exceeding 95% (Fig. 1F) and was inserted into BKB-luc to flank the firefly-luc gene. Notably, in natural viral genomes, highly stable structures like 25 nts of perfect complementarity are not observed. Interestingly, we did not observe any reduction of the firefly-luc expression relative to renilla-luc (Fig. 1G), suggesting that the reduction of firefly-luc by P3 is specific to viral helices. Together, our minigenome system suggests that the structural pair P3 has the activity to medicate Vp recombination.

### Examine the role of P3 in facilitating Vp recombination during viral infection

To examine the role of P3 in Vp recombination in the context of viral infection, we first designed a modified SARS-CoV-2 genome in which the entire hotspot B region spanning orf7a to N, including both break and rejoin sequences, was replaced with either the luciferase reporter backbone alone (BKB-luc) or the same backbone with P3 structures (P3, Fig. 2A). We predicted the base pairing between the inserted rejoin region (P3-R3) and break region (P3-B2) of P3 within the full-length viral genome background and identified a 12nt helix with base pairing probability greater than 95% (Fig. 2B). Full-length virus genomic plasmids containing BKB-luc or P3 were then generated using a yeast-based assembly system(Xu et al. 2026). Because these recombinant viruses lack N, which is essential for viral assembly and budding, we rescued and serial passaged BKB and P3 viruses in VeroE6 cells constitutively expressing SARS-CoV-2 N (VeroE6:N), as illustrated in Fig. 2C. Briefly, VeroE6:N cells were transfected with either BKB or P3 genomic plasmid, with each plasmid transfected into two independent wells corresponding to Lineages 1 (L1) and 3 (L3). Supernatants collected from the transfected cells (Pass0) were subsequently used to infect VeroE6:N cells at an MOI of 0.01 for serial passaging. Viral passaging initiated from Pass0L1 was performed in two independent replicates (L1 and L2), whereas passaging initiated from Pass0L3 was performed in a single replicate (L3). Additionally, supernatants from each passage were used for virus titration and monitoring the expression level of two reporters via DLR assays. Virus titers were determined based on the renilla-luc expression at the endpoint dilution.

**Figure 2.**
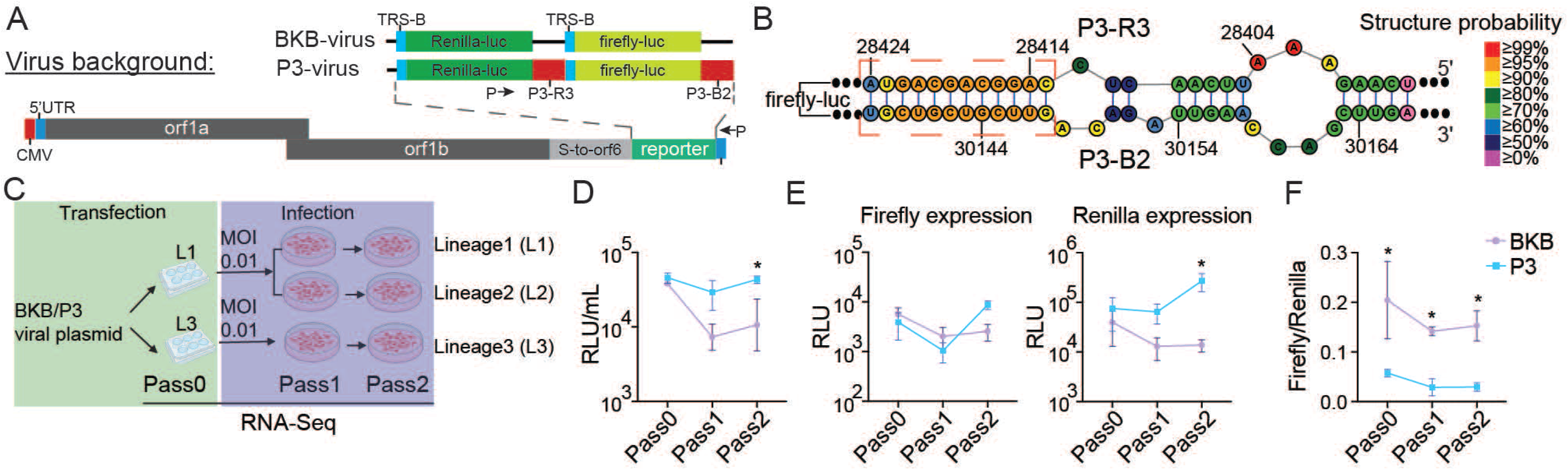
Validation of P3 function during viral infection. **(A)** Segments of BKB-luc and P3 (excluding both UTRs) were inserted into a defective viral genome backbone lacking ORF7a–N. Recombinant genomes were generated by yeast recombination and transfected into VeroE6:N cells for viral rescue. **(B)** Predicted RNA structure of P3 in the context of the viral genome. **(C)** Schematic of the rescue and serial passage strategies for BKB-virus and P3-virus. Two independent transfections of plasmids containing the full-length BKB or P3 viral genomes were performed in VeroE6:N cells to rescue viruses. The resulting supernatants (Pass0) were then serially passaged in VeroE6:N cells at an MOI of 0.01 to generate Pass1 and Pass2 virus stocks. For the first transfection (Pass0L1), the Pass0 supernatant was passaged in parallel in two independent wells, designated Lineage 1 (L1) and Lineage 2 (L2). For the second transfection (Pass0L3), the Pass0 supernatant was passaged in a single well following the same protocol, generating Lineage 3 (L3). DLR and deep sequencing were performed for all viral stocks to monitor the DVG formation. **(D)** BKB and P3 viruses were tittered at each passage via TCID50. Titters were calculated based on the renilla-luc expression at the endpoint dilution. **(E-F)** The average expression of individual firefly-luc and renilla-luc reporters **(E)** was determined via DLR assays using supernatants at harvest. The firefly/renilla ratio **(F)** were shown for each passage. Ratios and expression levels were calculated by averaging data from the 5⁻¹, 5⁻² dilutions. N=2-3, mean ±SEM, * p < 0.05 by two-way ANOVA followed by Šídák’s multiple comparisons test.

We observed that the BKB virus exhibited similar titers as P3 virus at Passage 0 (Pass0) but had lower titers than the P3 virus at Pass1 and Pass2 (Fig. 2D). Firefly-luc expression was similar between BKB and P3 viruses, whereas the P3 virus exhibited higher renilla-luc expression than BKB virus, particularly at Pass2 (Fig. 2E). As a result, the firefly/renilla ratio was significantly lower in the P3 virus than in BKB across all three passages (Fig. 2F). These results indicate that, compared with BKB virus, the P3 virus exhibited reduced firefly-luc expression relative to renilla-luc beginning at Pass0, potentially due to more frequent recombination within the firefly luciferase region during infection.

### Insertion of the paired P3 structure increased the viral polymerase recombination within the genomic region they span during infection

To examine and compare the exact DVG recombination sites between BKB and P3 viruses, we extracted RNAs from viral stocks of all passages and performed bulk RNA-seq. BKB and P3 viruses exhibited similar levels of total viral reads, total DVG reads, and total unique DVG species across passages 0, 1, and 2 (Fig. 3A, all DVGs identified in virus stocks were listed in Table S2). To account for differences in the abundance of full-length viral genomes among different viral stocks, we further normalized the total DVG reads to the total viral reads to calculate the DVG junction frequency (Jfreq). Consistent with the total DVG counts, Jfreq was also similar between BKB and P3 viruses (Fig. 3A).

**Figure 3.**
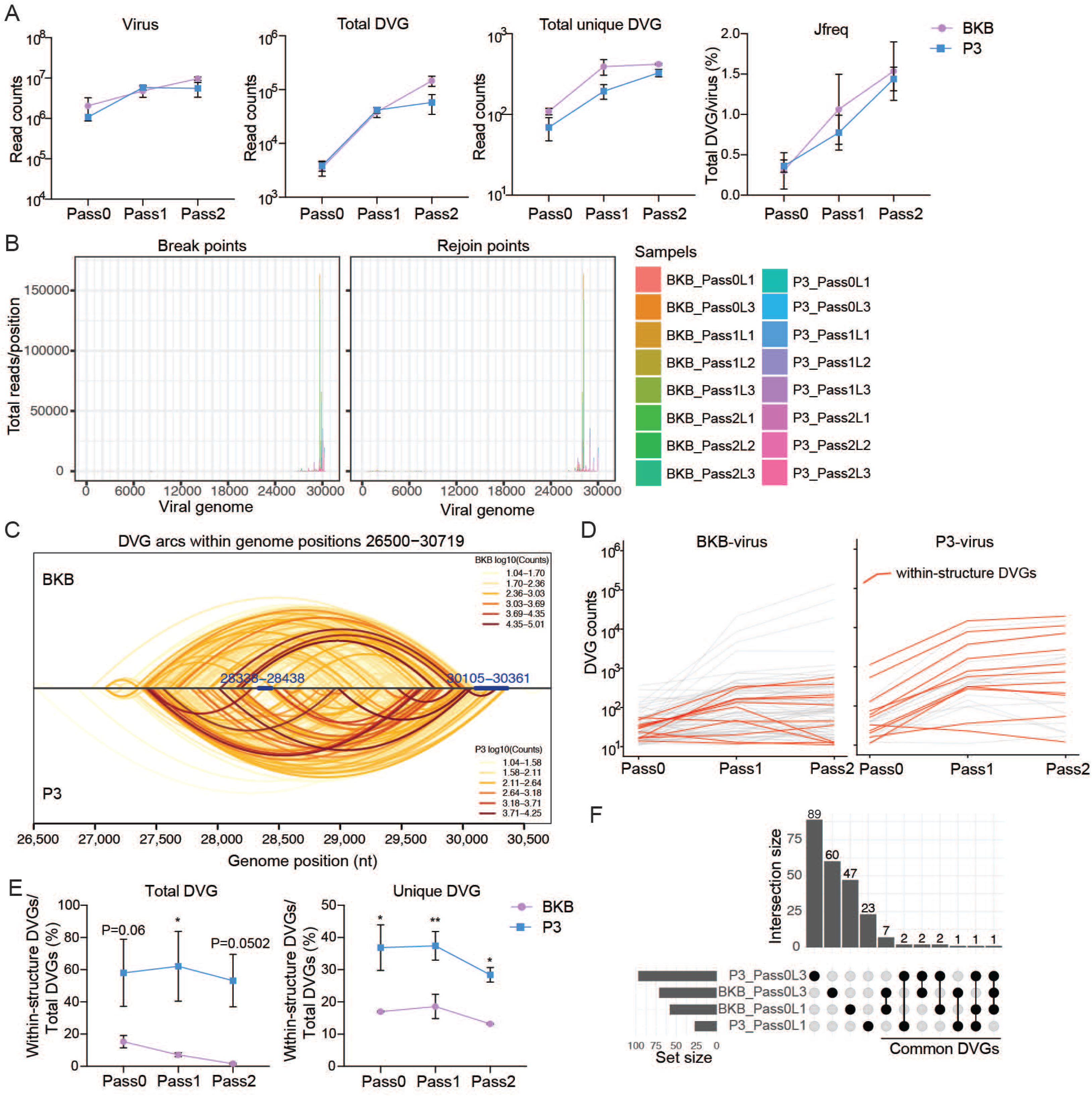
Insertion of the paired P3 structure increased DVG formation within the genomic region they span. All virus stocks were subjected to deep sequencing. **(A)** showing the total abundance of viral reads, DVG junction reads, and unique DVG junction reads, as well as the Jfreq for BKB- and P3-viruses across all passages. **(B)** Break point (V’) and rejoin point (E’) distributions by total DVG counts per position for all examined samples. Only negative sense of DVGs were shown in this figure and positive sense DVGs were shown in Fig. S1A. **(C)** The arc plot showed DVGs with recombination sites between 26500 and 30719. DVGs from BKB viruses were on top and DVGs from P3 viruses were at bottom. Blue thick line indicated the two P3 structural sequences with their genomic positions labeled on top. **(D)** Line plots showed the abundance trajectories of individual DVG species (negative sense) that persisted across passages Pass0-Pass2 in both viruses. DVGs formed within the genomic region spanning the paired P3 structure were highlighted in red. Plots for positive sense DVGs were shown in Fig. S1B. **(E)** Percentages of total DVGs (left) and unique DVG species (right) formed within the genomic region spanning the paired P3 structures relative to all DVGs detected across the viral genome. **(F)** An UpSet plot was generated for negative sense DVGs to visualize the shared DVG species among two or more Pass0 viral stocks. The UpSet plot of shared DVG species of positive sense was shown in Fig. S1C.

We previously identified 2 major hotspots, A and B, for DVG recombination sites in *in vitro* infections(Zhou et al. 2023). To examine whether these hotpots were again observed in this experiment, we graphed the distribution of DVG break and rejoin points. Hotspot B was the dominant location for DVG recombination sites in general (Fig. 3B for negative sense DVGs, positive sense DVGs was shown in Fig. S1A). Interestingly, this hotspot was the region where P3 was identified and inserted into the modified SARS-CoV-2 genome. To better compare DVG recombination patterns in this region between the BKB and P3 viruses, we generated arc plots focusing on DVGs with recombination sites located between genomic positions 26,500 and 30,719 (the arc plot of whole genome shown in Fig. S1B). For simplicity, we refer to DVGs with both recombination sites located between the two P3 structural elements spanning the firefly-luc gene as “within-structure DVGs.” We found that all abundant DVG species (dark red lines) in the BKB virus had one recombination site located outside the P3 structural elements (highlighted in blue), with these sites falling into the renilla-luc gene. Although the P3 virus also contained DVGs with recombination sites outside the P3 structure, it contained more within-structure DVGs compared with the BKB virus (Fig. 3C). To further confirm this observation, we first focused on DVG species that persisted across all passages and plotted their individual abundance trajectories from Pass0 to Pass2, with within-structure DVGs highlighted in red. None of the dominant, fast-accumulating DVG species in the BKB virus were within-structure DVGs, whereas most dominant DVGs in P3 virus had recombination sites within the structure (Fig. 3D and Fig. S1C). Notably, the dominant DVGs in the BKB virus (top grey lines) appeared to accumulate more rapidly than the dominant DVGs in the P3 virus (top red lines in Fig. 3D).

Then, the percentage of total within-structure DVGs over entire DVG population were calculated and compared between the BKB and P3 viruses. On average, approximately 60% of total DVGs in P3 virus were within structure, compared with less than 20% in the BKB virus (Fig. 3E, left). Some DVGs might replicate themselves and consequently accumulate to higher level during serial passaging as shown in Fig. 3D. To exclude the potential effect of differential accumulation rate of different DVG species on the percentage and better reflect the generation status, we counted each unique DVG species equally as one and found that the percentage of unique within-structure DVGs was consistently higher in the P3 virus than in the BKB virus (Fig. 3E, right). As a control, we calculated the percentage of DVGs outside of hotspot B (DVGs with either the break points or rejoin points located before position 26,500) and found no significant difference between the BKB and P3 viruses (Fig. S1D). Together, these findings indicated that the P3 virus generated within-structure DVGs at much higher frequency compared with the BKB virus. Finally, consistent with the previous report(Zhou et al. 2023), we identified very few common DVG species among four Pass0 viral stocks, indicating that the independent transfection replicates generated largely distinct DVG species (Fig. 3F and Fig. S1E, all common DVGs were listed in Table S3). In summary, the RNA-seq data demonstrate that the P3 structure promotes viral polymerase recombination within the region it spans during infection.

### 12nt helix structure in P3 was responsible for Vp recombination in mini-replicon system

To identify the key interactive sites of P3 mediating Vp recombination, we utilized a mini-replicon system again. Previously, we predicted a high-probability 12nt helix formed by base pairing between P3-R3 and P3-B2 (two P3 structural sequences) in the context of the viral genome (Fig. 2B). Here, we similarly predicted the RNA-RNA interaction between P3-R3 and P3-B2 within the minigenome backbone. The identical 12nt helical region was identified again with the base pairs with estimated formation probability of >90% (highlighted by the red dashed rectangle in Fig. 4A). To test whether this 12nt helix is critical for P3 function in facilitating Vp recombination, we designed the first set of P3 mutants based on these predictions (Fig. 4B). In the P3-impair construct, two nucleotide substitutions (blue arrows) were introduced in the top strand (R3 region) to substantially reduce the formation probability of the 12nt helix. The two-nucleotide changes interrupt canonical base pairing (at pairs 1311-3042 and 1315-3038). In response, the other pairs in in the 12nt helix are reduced to probabilities in the folding ensemble of ∼10^-6^. To better distinguish the effects of mutating structures from altering sequence composition, two additional mutations were introduced in the bottom strand (B2 region) on the P3-impair background to generate the P3-restore construct. This construct restores base pairing and recovers the probabilities of the base pairs in the helix to >80%. In the P3-enhance construct, an additional mutation was introduced in the bottom strand on top of P3-restore; relative to P3-restore, P3-enhance forms a 13nt helix (one additional base pair compared to WT) with increased stability. Finally, we constructed an artificial P3 in which the 12nt helix was replaced with the previous non-viral 25nt perfectly complementary sequence (P3-replace). Consistently, DLR assays showed a significant reduction in firefly-luc expression relative to renilla-luc in P3, indicating its ability to mediate Vp recombination. Notably, P3-impair lost this activity, whereas P3-restore largely recovered it. These results strongly suggest that the 12nt helix structure, rather than its specific sequence, is critical for Vp recombination. Furthermore, P3-enhance exhibited a similar ability to mediate Vp recombination as P3 and P3-restore, whereas P3-replace, which contains a highly stable artificial 25-nt perfectly complementary structure, completely lost the ability to mediate Vp recombination (Fig. 4C). Taken together, these mutagenesis data demonstrate that the 12nt helix structure is responsible for P3-mediated Vp recombination and that an optimal level of RNA structural stability is crucial to facilitate the Vp recombination.

**Figure 4.**
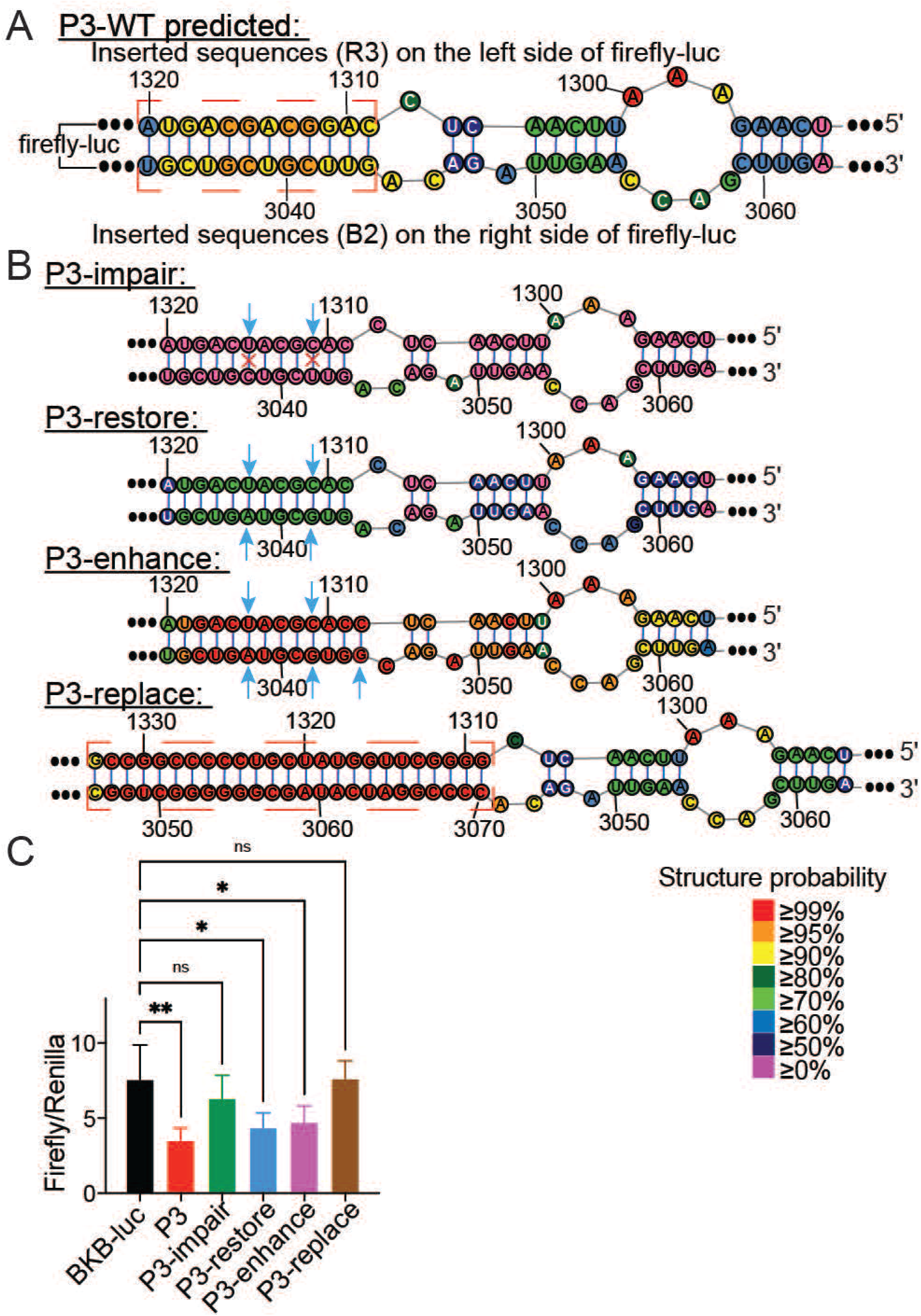
The 12-nt helix is critical for P3-mediated viral polymerase jumping. **(A)** Predicted RNA structure of P3 generated by RNAstructure. The 12-nt helix (red dashed box) showed the highest formation probability (>90%). The upper and lower strands correspond to the rejoin and break regions, respectively. **(B)** Predicted RNA structures of P3 mutants with corresponding probabilities of 12nt helix formation. Blue arrows indicated introduced mutations. The color scale represents base-pairing probability at each position. **(C)** P3 mutants from (B) were transfected into 293T cells with or without Vp, followed by DLR assays. Firefly and Renilla expression were first normalized as Vp+/Vp− ratios, and the Firefly ratio was further normalized to Renilla, yielding the final Firefly/Renilla values. All constructs were compared to BKB-luc for statistical analysis. N = 8, mean ±SEM, *p < 0.05, **p < 0.01 by one-way ANOVA with Bonferroni multiple comparisons test.

### Genomic sequence adjacent to 12nt helix in P3 was dispensable for its function

Next, we sought to assess whether sequences adjacent to the 12nt helix contribute to Vp recombination. To do this, we constructed three additional P3 mutants (Fig. 5A). In the P3-12nt construct, the wild-type 12nt helix was replaced with an artificial 12nt helix (highlighted by the red dashed rectangle, with estimated base pairing probability >50%), while preserving the surrounding sequences and structures. In the shuffle4 construct, the wild type 12nt helix was retained, but all adjacent nucleotides were shuffled to disrupt the surrounding structures and sequences. As a negative control, shuffle1 contained a complete shuffle of the P3 structural pair, eliminating interactions between the break and rejoin regions. DLR data showed that both P3-12nt and shuffle4 exhibited similar activity to P3, as evidenced by reduced firefly-luc expression relative to renilla-luc (Fig. 5B). As expected, shuffle1 showed no reduction compared to BKB-luc, similar to P3-replace, indicating a complete loss of function (Fig. 5B). These results suggest that sequences adjacent to the 12nt helix play a minimal role in mediating P3 activity.

**Figure 5.**
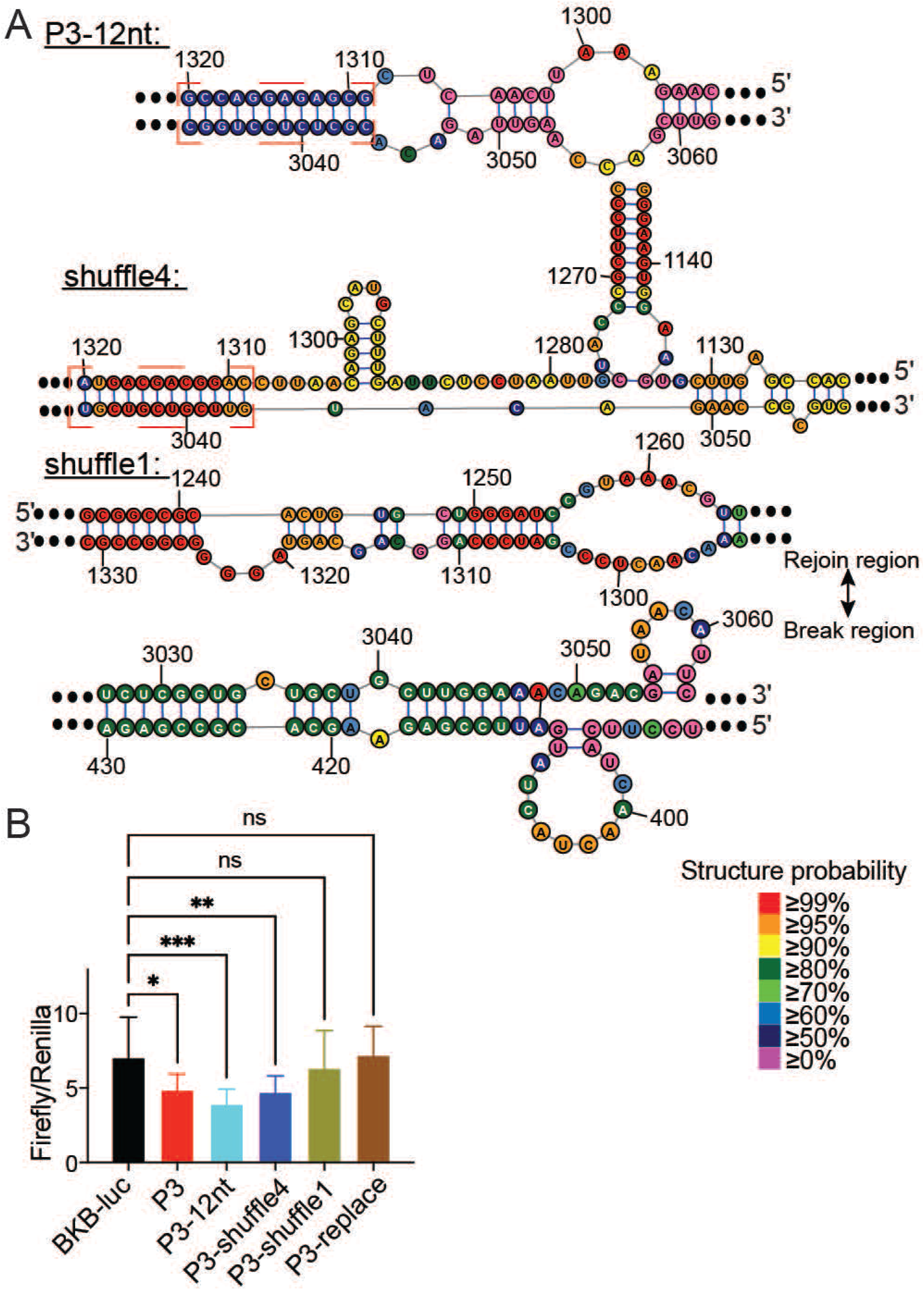
Genomic sequence adjacent to 12nt helix in P3 was dispensable for its function. **(A)** Predicted RNA structures of additional P3 mutants and controls. P3-12nt replaced the WT helix with an artificial 12nt helix (red dashed box) of different sequences without disrupting adjacent regions. Shuffle 4 retains the WT helix <u>(red dashed box)</u> while shuffling flanking sequences to disrupt peripheral structures. In shuffle1, inserted sequences do not pair with each other but instead form alternative interactions. The color scale represents base-pairing probability at each position. **(B)** Constructs from (A) were transfected into 293T cells with or without Vp, followed by DLR assays. Firefly and Renilla expression were first normalized as Vp+/Vp− ratios, and the Firefly ratio was further normalized to Renilla, yielding the final Firefly/Renilla values. All constructs were compared to BKB-luc for statistical analysis. N = 8, mean ±SEM, *p < 0.05, **p < 0.01, ***p < 0.001 by one-way ANOVA with Bonferroni multiple comparisons test.

### Validation of 12nt helix by chemical mapping

To test whether the P3 helix forms in the mini-replicon construct (Fig. 4A), we mapped *in vitro*-transcribed RNA using SHAPE (NMIA), DMS, and CMCT agents. These agents preferentially react with nucleotides that are unpaired, at the end of helices, in G-U pairs, or adjacent to G-U pairs. An additional mapping experiment was performed on the P3-impair construct (Fig. 4B) and 5’UTR as negative and positive controls.

Figure 6 shows the results of the chemical mapping experiments, superimposed on the predicted structure for P3. For the P3 sequence (Fig. 6A), the mapping is entirely consistent with the formation of the helix involving 1309-1320 paired to 3033-3044. A strong DMS modification occurs at A1320 and a strong CMCT modification occurs at U3033, which are paired at the end of the helix. Two strong CMCT modifications occur in positions U3041 and U3043, which are in a G-U pair and adjacent to a G-U pair, respectively. The other two helices, which are estimated to have lower pairing probability because of alternative structures, are not entirely consistent with the mapping data. This is expected when an ensemble of structures is formed because the observed mapping data is the average across the alternative structures(Spasic et al. 2018; Mustoe et al. 2019; Tomezsko et al. 2020). To test this, we generated a sample of alternative secondary structures. One of the sampled structures, in conjunction with the structure in 6A explains the diversity of strongly modified nucleotides (Fig. S2).

**Figure 6.**
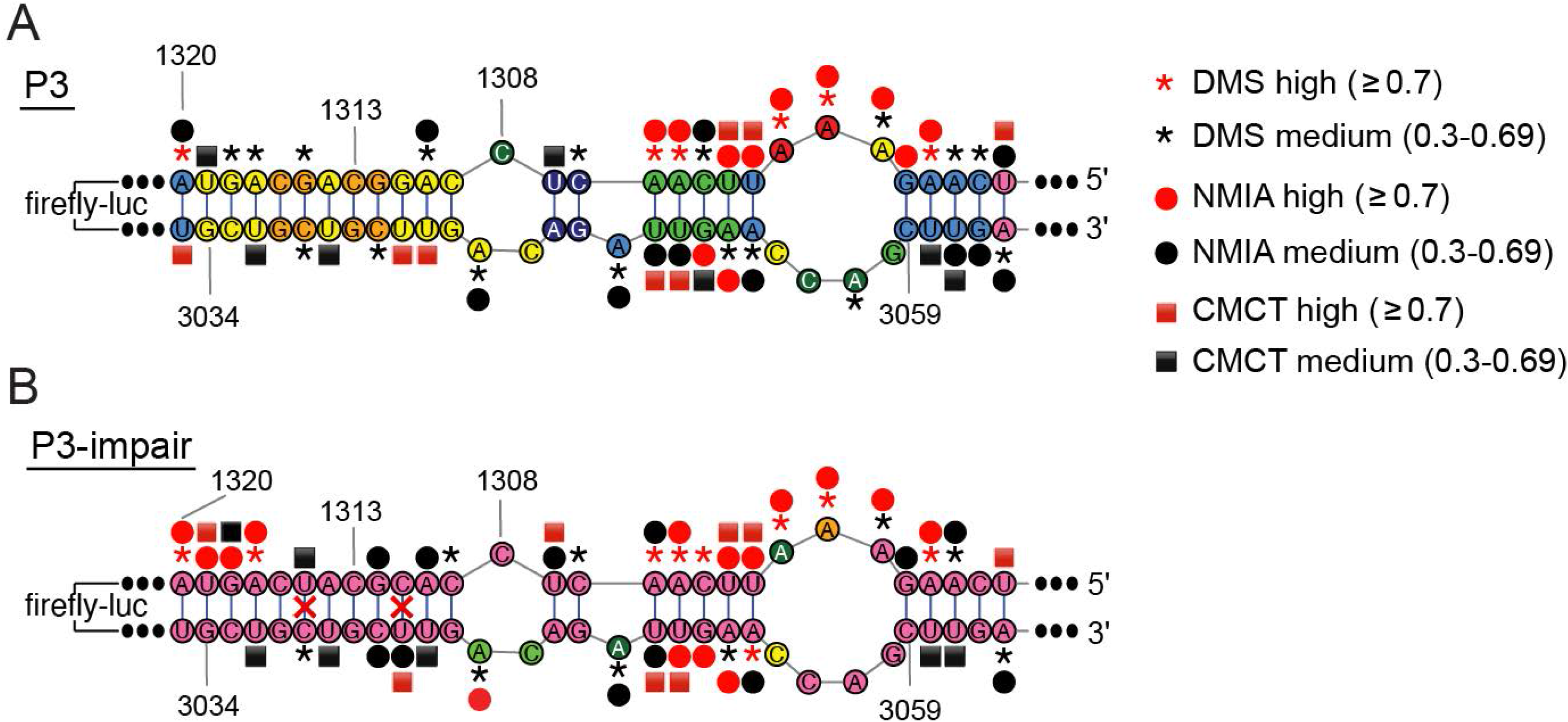
Chemical mapping pf RNA-RNA interaction pf P3 structure. (A) CMCT, DMS, and NMIA probing data (stratified as strong and medium) for P3 superimposed on the predicted structure. Nucleotide colors indicate estimated base pairing probabilities, as indicated in Figure 2B. (B) Probing data for P3-impair, superimposed on the P3 structure. Base pairing probabilities are estimated using the P3-impair sequence as indicated in Figure 4B.

For P3-impair, our expectation is that the structure found in P3 does not exist with any appreciable probability, although the P3-impair sequences will be in an ensemble of base paired structures with other regions. The mapping data are consistent with the disruption of the structure (Fig. 6B). A set of strong reactivities is observed in nucleotides in 1317-1320 that were not observed in the P3 sequences (Fig. 6A), suggesting these nucleotides are less paired overall in P3-impair. Nucleotides 3033-3044 also have altered and generally lower reactivity, suggesting that these nucleotides might have found alternative pairing partners in P3-impair.

As a control, we resolved the chemical mapping data at the 5ʹ UTR of both P3 and P3-impair. Fig. S3 shows the superposition of the data on the secondary structure for this region(Ziv et al. 2020; Huston et al. 2021; Li et al. 2021). The known structure elements at the 5ʹ end extend into the coding region for polypeptide 1a (nsp1), which is deleted in the minigenome constructs. Therefore, the mapping data is inconsistent with the known structure starting at U78. However, from the 5ʹ end to U77, the mapping data are consistent with the accepted structure and similar for P3 and P3-impair.

## Discussion

Viral recombination plays an important role in virus evolution by generating genetic diversity, facilitating the emergence of new viral variants, and potentially enabling viruses to overcome species barriers. Viral recombination can be broadly classified into homologous and non-homologous recombination. Homologous recombination involves template switching between homologous or highly similar genomic sequences, whereas non-homologous recombination occurs between two distinct genomic regions. As its name implies, sequence homology is an important determinant of homologous recombination; however, the molecular mechanisms that govern non-homologous remain poorly understood. Non-homologous recombination has been studied extensively in coronaviruses, particularly in the context of discontinuous transcription, a highly frequent template-switching process required for the production of subgenomic mRNAs(Sola et al. 2015). This process is mediated by transcription-regulating sequences (TRSs) located within the 5′ leader region (TRS-L) and upstream of individual viral genes (TRS-B). During negative-strand RNA synthesis, the viral polymerase initiates synthesis at the 3′ end of the genomic RNA and pauses upon encountering a TRS-B. Base pairing between the TRS-L and the nascent complementary TRS-B (cTRS-B) facilitates template switching, allowing the viral polymerase to transfer to the 5′ leader region and continue synthesis to generate subgenomic RNAs. Thus, TRS-mediated template switching is primarily guided by sequence complementarity between TRS-L and cTRS-B(van Hemert et al. 2008; Sola et al. 2015; Brant et al. 2021). Importantly, sequence complementarity alone may not fully explain the high efficiency of this long-distance template-switching process. Studies in transmissible gastroenteritis virus (TGEV) demonstrated that long-range RNA–RNA interactions can bring the physically distant TRS-L and TRS-B regions into close proximity, thereby facilitating polymerase transfer during discontinuous transcription(Mateos-Gomez et al. 2013).

Disruption of these RNA–RNA interactions reduced transcriptional efficiency, providing experimental evidence that higher-order RNA structures contribute to efficient template switching. Similar long-range RNA–RNA interactions involving TRSs have also been identified in SARS-CoV-2(Ziv et al. 2020; Zhang et al. 2021), supporting a role for higher-order RNA organization in regulating its discontinuous transcription.

Not all non-homologous recombination events result in viral subgenomic mRNAs. Deletion DVGs represent another class of viral RNAs generated from non-homologous recombination but with recombination sites largely distinct from TRSs. Previous studies have shown that SARS-CoV-2 DVG recombination sites are enrich with uridines (Us)(Gribble et al. 2021). Additionally, SARS-CoV-2 Nsp15, a viral endonuclease targeting uridines (EndoU), plays an important role in regulating non-homologous recombination(Gribble et al. 2021). Zhou et al. demonstrated that a catalytically inactive EndoU mutant virus reduced subgenomic mRNA production while increasing DVG abundance, resulting in reduced viral load in hamsters.

Interestingly, despite the reduced virus burden, loss of EndoU activity dysregulated the inflammation in the lung leading to similar diseases compared to that observed in WT virus infection(Zhou et al. 2025).

Using DVGs containing genomic deletions, we previously identified several hotspots for TRS-independent non-homologous recombination during SARS-CoV-2 infection(Zhou et al. 2023). Among these, hotspot A is characterized by large genomic deletions, resulting from long-range template switching by the viral polymerase. In contrast, hotspot B produces smaller deletions within the genomic region encoding orf7a/7b, orf8, and N, suggesting that the recombination within this region occurs over relatively short genomic distances. In our previous analysis, we did not identify conserved sequence homology surrounding the DVG recombination sites. Instead, using bioinformatic approaches, we observed a strong correlation between RNA secondary structures and DVG recombination sites, with the strongest association between local RNA secondary structures and recombination sites within hotspot B(Zhou et al. 2023). On one hand, this finding is consistent with reports from other positive sense RNA viruses, including poliovirus(Kuge et al. 1986) and chikungunya virus(Levi et al. 2024), in which RNA secondary structures have been implicated in their DVG generation(Brennan and Sun 2024). On the other hand, it raises the possibility that DVG recombination in different hotspots may be influenced by distinct RNA features. Large deletions, such as those observed in hotspot A, may rely more on sequence homology, similar to TRS-mediated recombination, whereas smaller deletions, such as those observed in hotspot B, may be more strongly influenced by local RNA secondary structures. Interestingly, a similar observation was recently reported in porcine reproductive and respiratory syndrome virus, an arterivirus that shares a similar genome organization with coronaviruses(Song et al. 2026). Finally, hotspot B also overlaps with a previously reported hotspot for homologous recombination in coronaviruses(Yang et al. 2021), suggesting that the RNA structures underlying DVG formation in this region may also contribute to homologous recombination. Therefore, defining the structural features that confer high recombinogenic potential may provide broader insights into the molecular mechanisms governing viral recombination.

To further understand the role of local RNA secondary structures in Vp recombination that generates DVGs, we established a mini-replicon system to screen the DVG associated RNA structures in SARS-CoV-2 genome. We developed this system based on a previous study showing that co-transfection of viral nsps with a shortened mini-genome can recapitulate viral RNA synthesis observed during infection(Luo et al. 2021). We inserted the structures of interest flanking the second reporter (firefly luciferase), whose expression largely depends on viral polymerase activity, and used the first reporter (renilla luciferase), positioned upstream of the inserted structures, as a normalization control. In this setup, structure-mediated Vp recombination reduces firefly-luc expression with little affect on renilla-luc, resulting in a decreased firefly/renilla ratio. We tested 5 pairs of concatenated RNA structures in hotspot B (Table 1), and the P3 structure produced the most pronounced reduction in this ratio, suggesting P3 has the activity to promote viral recombination. P3 structure is the local structure in N coding region. Using secondary structure prediction, we identified a 12nt helix within P3 with a high probability of formation. Disruption of this helix (P3-impair) reduced recombination efficiency, whereas restoration of the helix (P3-restore) rescued recombination activity. Notably, the P3-12nt construct, which preserves the helical structure but contains entirely different nucleotide sequences, retained its activity. Similarly, the shuffle4 construct, which disrupts sequences adjacent to the 12nt helix, exhibited activity comparable to P3. Together, these results highlight the critical role of RNA secondary structure, rather than primary sequence, in facilitating Vp recombination. In shuffle 4, we shuffled the composition of the adjacent nucleotides, while the overall A, T, C, and G content remained the same. According to previous studies, viral genomic regions with U-rich content tend to have more recombination activity(Gribble et al. 2021). To fully exclude the impact of sequence on P3 helices, additional mutants with adjacent sequences bearing high AT, CG, or U content, are necessary.

While the mini-replicon system provides a simplified, efficient, and easy-manipulating platform to examine and screen the ability of RNA secondary structural candidates in facilitating Vp recombination, results might not fully capture the complexity of full-length virus infection. Therefore, to further evaluate whether the P3 structure retains its role under viral infection, we extended our study to a reverse genetic system leveraged on a yeast-based assembly approach (Fig. 2A). We rescued two viruses containing BKB-luc and P3 and observed that firefly/renilla ratio was reduced in the P3 virus compared to the BKB virus in two independent rescue and passaging experiments, consistent with the results from the mini-replicon system. To compare recombination sites of DVGs between two viruses, RNA-seq was performed on all viral stocks. We found that the major DVG species in BKB virus typically contained one recombination site within the renilla-luc gene and the other within the firefly-luc gene (referred to outside the structure region), resulting in reduced expression of both luciferase reporters. Although the P3 virus also generated this type of DVG, it produced a greater number of DVGs with both recombination sites located within the genomic region spanned by the P3 structure (referred to within the structure region), which selectively reduced firefly-luc expression. These findings are consistent with the DLR results and further suggest that the titers of both viruses, especially for BKB virus, are underestimated. Consequently, the actual MOI during serial passaging was likely higher than 0.01, creating an infection condition that favors the enrichment of DVG particles. When quantifying within-structure DVGs, we found that approximately 60% of total DVGs in P3 virus were within the structure region, compared with less than 20% in BKB virus. However, this striking difference may reflect more efficient replication of within-structure DVGs in P3 virus rather than a higher frequency of DVG generation within this region. To rule out this possibility, we quantified unique DVG species, counting DVGs with the same recombination sites as one regardless of their junction read counts. Again, we observed a significantly higher percentage of unique DVGs within the structure in P3 virus than in BKB virus across all passages. In addition, we examined the accumulation kinetics of DVG species that persisted across all passages using line plots (Fig. 3D). The dominant DVGs in BKB virus (top gray lines, outside structure region) appeared to accumulate more rapidly than the dominant DVGs in P3 virus (top red lines, within structure region), suggesting that within-structure DVGs may replicate less efficiently than DVGs generated outside the structure but within hotspot B. This may also explain the gradual decrease in the percentage of within-structure DVGs during serial passaging (Fig. 3E). Together, these data provide direct evidence that the P3 structure promotes viral recombination within the genomic region it spans during infection.

Interestingly, we noticed that the recombination sites of the major DVGs in P3 virus were located within the firefly-luc gene rather than within or near the P3 structural sequences themselves. One possibility is that the interaction between the two P3 structural sequences through the 12nt helix brings RNAs within close to each other, increasing the likelihood of polymerase jumping within this region while limiting their interactions with other genomic regions. To our knowledge, this is the first demonstration that a defined viral RNA structure can promote non-homologous recombination within a large viral genome during infection in the presence of nucleocapsid protein. It will be interesting to determine whether such structure can similarly promote recombination between two distinct genomic RNA templates in future studies.

To further verify the RNA-RNA interaction sites in P3 structures, we probed the RNA structure using DMS, CMCT, and SHAPE agents (Fig. 6). These data supported our hypothesis that P3 forms the base pairs in the 12 base-pair-long helices at the left of Fig. 4A with high probability (≥0.9). The helices to the right are composed of less probable pairs and the mapping data are consistent with these forming multiple alternative structures at equilibrium. Mapping data are also consistent with P3-impair forming an alternative structure that disrupt the 12 base-pair-long helices.

One limitation of this study is that, although we identified a 12nt helix that is critical for P3 structure function in the mini-replicon system, we did not directly demonstrate its role during viral infection. We predicted the RNA–RNA helix between the two P3-impair sequences in the context of the full-length viral genome. Future studies using redesigned mutations that specifically disrupt the 12nt helix in the context of virus genomic background could be used to show a direct relationship during viral infection. Furthermore, BKB virus predominantly generated DVGs within hotspot B despite lacking the P3 structure and viral sequences within this hotspot. This suggests that P3 is not the only factor influencing DVG recombination within this hotspot and that other RNA structures or unidentified factors may also contribute to recombination.

In summary, our findings suggest that local RNA secondary structures play critical role in mediating the Vp recombination activity and identified a genomic structure can significantly increase the frequency of recombination within the region it spans during infection. The systems established here enable us to identify possible RNA structures, precisely design and test hypothesis in the mini-replicon system, and further validate results under near-native infection scenarios. This provides a framework to screen more local RNA secondary structures for their activities to facilitate Vp recombination in SARS-CoV-2 genome.

## Materials and methods

### Cells and plasmids

HEK293T and VeroE6:N cells, cells constitutively expressing SARS-CoV-2 N protein, were incubated at 37°C 5% CO_2_ in tissue culture media (TCM) containing Dulbecco’s Modified Eagle’s Media (DMEM, Gibco) with 10% fetal bovine serum (FBS), 1mM sodium pyruvate (Gibco), 2mM L-glutamate (Gibco) and 50μg/mL gentamicin (Gibco). VeroE6:N cells were generated using lentivirus and published in(Brennan et al. 2026) and cultured in TCM supplemented with 8 μg/mL of puromycin (Takara). All plasmids were constructed in the pcDNA3 expressing vector. The backbone minigenome system plasmid (BKB-flow) contains the 5′ and 3′ UTR, two fluorescence reporter genes (mcherry and miRFP670) under body TRS of N gene. The backbone minigenome system plasmid (BKB-luc) contains the 5′ and 3′ UTR, two luciferase reporter genes (renilla and firefly luciferase) under body TRS of N gene (Figure 1A). The three helper plasmids, PS2A, PS2B, and PS2AN, were obtained from Dr. Hui Zhang’s group (Chuangdong Academy of Medical Sciences)(Luo et al. 2021) and were used to express all nsp proteins to assemble a fully functional SARS-CoV-2 viral polymerase complex. The designated viral structure pairs (actual sequences shown in Table 1) were inserted flanking the second reporter, firefly luciferase. The break and rejoin sequences were directly amplified from SARS-CoV-2 virus, Hong Kong strain. Mutations of P3 were introduced into pcDNA3-P3 using QuikChange II XL Site-Directed Mutagenesis Kit (Agilent). A 25-bp helix with complete complementarity was designed using the design program in RNAstructure(Bellaousov et al. 2018). The target structure was a stem-loop with a 25-bp stem and a hairpin, and default parameters were used for the design(Zhu and Mathews 2025). The helix was then tested in the context of the complete sequence and verified to form with high base pairing probability. This helix was inserted into the BKB-luc or P3 via overlapping PCR. The break and rejoin region of shuffle1, shuffle4, and P3-12nt were entirely synthesized by GeneScript (NJ) and then inserted into BKB-luc.

### SARS-CoV-2 minigenome system

1.5×10^5^ HEK293T cells were transfected with SARS-CoV-2 minigenome BKB plasmids (BKB-flow, 50ng and BKB-luc, 50ng) along with PS2A (200ng), PS2B (200ng), and PS2AN (25ng). PEI and plasmids (3:1 PEI-to-DNA mass ratio) were mixed in Opti-MEM and incubated at room temperature for 10 minutes before being added to antibiotic-free 10% TCM. The medium was replaced with fresh antibiotic-free 10% TCM at 24 hours post-transfection. At 48 hours post-transfection, BKB-luc transfected cells were harvested and lysed using Passive Lysis Buffer (PLB) with shaking at 520 rpm for 15 minutes. The lysates were centrifuged at 13,000 rpm for 15 minutes at 4°C, and the supernatants were used for dual-luciferase reporter assays (DLR). For BKB-flow transfected cells, cells were harvested for flow cytometry.

### Dual Luciferase Reporter Assay (DLR)

The DLR assay system (Promega) was used following the manufacturer’s instructions. Luminescence signals were measured using a FLUOstar Omega filter-based multimode microplate reader (BMG Labtech). Firefly luciferase expression was first measured in the absence (Vp–) and presence (Vp+) of the three helper plasmids, with gain settings between 2500. For each construct, the Vp+/Vp– ratios were first calculated separately for firefly and renilla luciferase activities. The firefly/renilla ratio was calculated by dividing the relative firefly luciferase activity by the corresponding relative renilla luciferase activity. The resulting normalized values were used for comparisons among the constructs.

### Flow cytometry

BKB-flow transfected cells were collected at 48 hr post transfection, followed by fixation in 4% PFA for 15 min at dark at room temperature. Cells were washed 2x with FACS buffer (PBS with 1% FBS), followed by a BD FACSCanto II Flow cytometer. Data were analyzed by flowjo V10.

### SARS-CoV-2 reverse genetic system

The full-length genomic cDNA of SARS-CoV-2 was assembled into a bacterial artificial chromosome (BAC) backbone vector, pBeloBAC11. The pBeloBAC11 vector was modified to include a cytomegalovirus (CMV) immediate early promoter for transcription in mammalian cells, as well as yeast elements including the 2μ origin of replication and the URA3 selection cassette (promoter and marker), which were derived from the plasmid pYES2-Ub-M-GFP. The SARS-CoV-2 genome was placed under the control of the CMV promoter at the 5′ end. The 3′ terminus of the viral genome was engineered to include a 35-nucleotide poly(A) sequence, followed by the hepatitis delta virus ribozyme (HDVRz) and the bovine growth hormone (bGH) transcriptional terminator. The BKB and P3 viral cDNAs were assembled from seven overlapping fragments, which were amplified by RT-PCR from viral RNA (fragments 1-6) or amplified from synthetic plasmids (BKB-luc and P3 mini-replicon constructs, fragment 7). The modified pBeloBAC11 vector was amplified as two overlapping fragments by PCR. All DNA fragments were purified using a PCR purification kit (QIAquick PCR Purification Kit, Qiagen) according to the manufacturer’s instructions. The full-length pBeloBAC11-BKB and pBeloBAC11-P3 construct were assembled using a yeast-based homologous recombination system. Briefly, approximately 200 ng of each DNA fragment, including the pBeloBAC11 backbone fragments and viral genomic fragments, were combined and transformed into *Saccharomyces cerevisiae* competent cells using a polyethylene glycol (PEG)/lithium acetate (LiAc) mediated transformation protocol. Transformed cells were plated on SD/Ura⁻ agar plates and incubated at 30°C for 2 days. Individual colonies were selected and cultured overnight in SD/Ura⁻ broth at 30°C. pBeloBAC11-BKB and pBeloBAC11-P3 DNAs were extracted from yeast cells and subsequently electroporated into ElectroMAX™ DH10B cells for propagation. Transformed bacteria were selected on LB agar plates containing chloramphenicol, and pBeloBAC11-BKB and pBeloBAC11-P3 plasmids were purified using a Qiagen plasmid extraction kit, followed by the confirmation of deep sequencing (Plasmidsaurus). To rescue BKB-virus and P3 virus, 4 µg of the verified pBeloBAC11-BKB and pBeloBAC11-P3 were individually transfected into VeroE6:N cells (5×10^5^ cells per plasmid) with Lipofectamine 2000 (3:1 plasmid to Lipofectamine 2000 ratio). The plasmids and Lipofectamine 2000 were incubated in Opti-MEM at room temperature for 30 minutes before adding to the 10% antibiotics-free TCM. The medium was replaced with fresh antibiotics-free 5% TCM at 24 hours post-transfection. Cells were monitored for cytopathic effect (CPE), and supernatants were harvested when approximately half of the cells were dead (approximately 14–20 days post-transfection).

### Virus Titration

BKB-virus and P3 virus were titrated by TCID_50_ assay in 96-well plates. Briefly, VeroE6:N cells were infected with 1:5 serially diluted viral stocks and renilla luciferase was measured as stated in DLR section 1-day post infection. Positive wells were determined based on the mock infected wells and virus titer was quantified by renilla luciferase unit at the endpoint dilution using the Reed-Muench method.

### Serial passaging of BKB-virus and P3-Virus

Two independent transfections of pBeloBAC11-BKB and pBeloBAC11-P3 plasmids were performed. The resulting supernatants (Pass0L1 and Pass0L3) were serially passaged in VeroE6:N cells at an MOI of 0.01 through Pass2. For Pass0L1, two independent lineages (L1 and L2) were established, whereas for Pass0L3, one lineage (L3) was generated. Supernatants and infected cells were harvested 4–5 days post-infection at each passage for Pass1 and Pass2. The harvested supernatants were titrated and subsequently used for the next passage and for deep sequencing. Infected cells were lysed in 1× Passive Lysis Buffer (PLB) for dual-luciferase reporter (DLR) assays to determine the renilla expression, firefly expression, and firefly/renilla ratio.

### RNA extraction, RNA-seq, and DVG identification from virus stocks

Virus stocks were lysed in TRIzol LS (Invitrogen) and total RNAs were extracted according to the manufacturer’s specifications. Quality control assessments of RNA samples were performed with the Agilent Bioanalyzer. Library construction proceeded with 50ng-100ng of total RNA using the TruSeq Stranded Total Sample Preparation kit (Illumina) with Ribo-Zero ribosomal RNA depletion. Sequencing was performed on a NovaSeq6000 sequencer (Illumina) using a Novaseq SP-100 flow cell (Illumina) generating 100bp single-end reads giving ∼50 million reads per sample. DVGs were identified from deep-sequencing data using pipeline published elsewhere(Zhou et al. 2023). Briefly, the obtained reads were first aligned to the GRCh38 human reference genome using Bowtie 2 (v2.2.9) (Langmead and Salzberg 2012). The unmapped reads were analyzed using ViReMa (v0.25) to identify DVG junction reads. Junction reads containing the leader TRS (Break_Point or Rejoin_Point <85) or counts fewer than 10 were excluded. DVGs with recombination sites within genomic region containing P3 structure and firefly reporter were defined as DVGs within structure. Specifically, the Break_Point and Rejoin_Point of these DVGs were located between nucleotides 28,338 and 30,018 for the BKB virus, and between nucleotides 28,338 and 30,363 for the P3 virus. Because the BKB virus lacks the P3 structural sequence, the corresponding genomic coordinates in the BKB genome were converted to their equivalent positions in the P3 genome to facilitate direct comparison of DVG junctions in Fig. 3C. Specifically, BKB genomic positions 28,348–30,015 and 30,016–30,374 were converted to the corresponding P3 genomic positions 28,438–30,105 and 30,361–30,719, respectively. To obtain the viral reads fully aligning to the viral reference genome, the unmapped reads remaining after host-genome alignment were aligned to viral reference genome via Bowtie 2 (v2.2.9). Note that these viral reads included both non-DVG reads and reads aligned to regions of the genome homologous to DVGs (excluding the junction region) and therefore considered as total viral reads.

### RNA structure prediction

RNA secondary structure prediction was performed with RNAstructure 6.6(Reuter and Mathews 2010). We estimated base pairing probabilities using a partition function(McCaskill 1990; Mathews 2004) and assembled structures composed of probable base pairs using maximum expected accuracy structure prediction(Lu et al. 2009).

### RNA synthesis

DNA templates for in vitro transcription of P3 and P3-impair RNAs were generated by PCR using the corresponding pcDNA3-P3 and pcDNA3-P3-impair plasmids, respectively. PCR amplification was performed with the primers 5′-GTCATTCTCCTAAGAAGCTATTAAAATCACATGGGGATAGCA-3′ and 5′-TAATACGACTCACTATAGGGAGACCCAAGCTGGCTAGCG-3′. The resulting PCR products were purified using the PCR/DNA Clean-Up Purification Kit (EURx) and used as templates for RNA synthesis. P3 and P3-impair RNA transcripts were generated by in vitro transcription using the MEGAscript T7 Transcription Kit (Thermo Fisher Scientific) according to the manufacturer’s instructions. Following transcription, the RNA products were purified using the RNeasy MiniElute Cleanup Kit (Qiagen). The integrity and homogeneity of the purified RNAs were assessed by agarose gel electrophoresis.

### RNA folding

RNA samples were denatured in water at 80°C for 5 min and subsequently cooled slowly to 50°C. At this temperature, folding buffer was added, and the samples were further cooled gradually to 37°C. The final folding conditions were 50 mM HEPES (pH 7.5), 100 mM NaCl, and 10 mM MgCl₂. Following folding, RNA integrity and electrophoretic homogeneity were assessed by native electrophoresis on a 0.8% agarose gel at 4°C under low-voltage conditions. Under these conditions, each RNA sample migrated predominantly as a single band (Fig. S4).

### RNA structure mapping experiments

RNA chemical probing was performed with dimethyl sulfate (DMS), 1-cyclohexyl-(2-morpholinoethyl) carbodiimide metho-p-toluenesulfonate (CMCT), or N-methylisatoic anhydride (NMIA). RNA was incubated at 37°C with 19 mM DMS for 15 min, 30 mM CMCT for 30 min, or 5.6 mM NMIA for 40 min. Control samples were incubated under identical conditions in the absence of the respective probing reagent. Sites of chemical modification were identified by primer extension using 2 pmol RNA and 2 pmol of the corresponding sequence-specific primer. Reverse transcription was carried out at 55°C with SuperScript III reverse transcriptase (Thermo Fisher Scientific) according to the manufacturer’s instructions. Primer-extension products were resolved by capillary electrophoresis together with sequencing ladders generated by ddNTP termination, typically with ddGTP. 6-FAM-labeled primers were used for primer-extension analysis of DMS-, CMCT-, and NMIA-modified RNA, as well as the corresponding untreated control samples. Primers labeled with 5-JOE were used to generate the ddNTP sequencing ladders. Modified and control samples were analyzed in separate capillaries with the corresponding sequencing ladders. Capillary electrophoresis was performed at the Laboratory of Molecular Biology Techniques, Adam Mickiewicz University, Poznań, Poland. All chemical probing experiments were performed in at least three technical replicates.

Chemical mapping data were were analyzed with QuShape(Karabiber et al. 2013) and normalized using the boxplot approach(Hajdin et al. 2013; Sloma and Mathews 2015). For DMS (which predominantly identifies unpaired A and C) and CMCT (which predominantly identifies unpaired G and U), only the target nucleotides were used for determining the normalization factors. Strong modifications are those reactivities 0.7 and higher. Medium reactivities are greater than equal to 0.3 and less than 0.7. The actual activity of RNA derived from SHAPE and chemical mapping were shown in Table S4.

### Statistical analysis

All statistical analyses were performed with GraphPad Prism version 5.0 (GraphPad Software, San Diego, CA) and *R* v*3.4.1*. A statistically significant difference was defined as a *p*-value <0.05. by one way or two-way analysis of variance (ANOVA) with a *post hoc* test to correct for multiple comparisons, or Student’s t-test (based on specific data sets as indicated in each figure legend).

## Acknowledgement

We thank Haley Aull, Shahad Ahmed, and Nora Gilliam for their efforts to optimize the mini-replicon system during rotation. We also thank Dr. Hui Zhang for providing us the constructs expressing all non-structural proteins of SARS-CoV-2. We thank Dr. Gaochan Wang for the help of DVG analyses.

